# Disruption of *Dpysl2* Causes Bilateral Optic Disc Cupping in Mice

**DOI:** 10.64898/2026.11.27.769746

**Authors:** Halit Yusuf Altay, Gokce Guldosuren, Mehri Ahmadian, Iskalen Cansu Topcu Okan, Yesim Tutuncu, Ghazaleh Kheirandish, Ahsen Morva, Murat Hasanreisoglu, Samed Ozer, Richard Bouffard, Matthew Lawrence, Albert Neutzner, Markus Tschopp, Cavit Agca

## Abstract

Optic disc cupping (ODC) is a hallmark of glaucomatous optic neuropathy, which can also occur in congenital optic nerve malformations such as morning glory disc anomaly (MGDA). Although several mouse models represent ODC phenotype, they are glaucomatous models with elevated intraocular pressure (IOP) and retinal ganglion cell (RGC) degeneration. Here, we report and characterize the unexpected identification of a bilateral ODC phenotype in dCas9-SPH^ki/ki^ mice, which express the SunTag-p65-HSF1 transcriptional activation system. Fundus imaging revealed a distinct excavation surrounding the optic nerve head, and optical coherence tomography demonstrated localized retinal thinning. dCas9-SPH^ki/ki^ animals also exhibited reduced visual acuity in the optomotor response assay. Unlike classical glaucomatous optic neuropathy, the ODC-like phenotype was not accompanied by elevated IOP or reduced expression of RGC-associated markers. A major finding of this study was the marked reduction in Dihydropyrimidinase-like 2 (*Dpysl2*) transcript expression in dCas9-SPH^ki/ki^ mice. As the dCas9-SPH transgene is integrated into intron 3 of the endogenous *Dpysl2* locus, this reduction is likely arising from insertional disruption of the gene. Together with the accompanying behavioral abnormalities, these findings suggest a potential regulatory role for *Dpysl2* in the development of the optic disc cupping phenotype and establish the dCas9-SPH mouse as a genetically defined model of bilateral congenital optic nerve dysgenesis. This provides a unique opportunity to investigate the molecular mechanisms underlying optic nerve malformations and related congenital optic neuropathies.

## Introduction

Optic disc cupping (ODC) is defined by structural alteration of the optic nerve head with an increased cup-to-disc ratio (1), resulting from neural tissue loss and structural remodeling of the lamina cribrosa (1–3). ODC is a hallmark of glaucomatous optic neuropathy and results in retinal ganglion cell (RGC) degeneration (4, 5). Although elevated intraocular pressure (IOP) is the critical risk factor in glaucoma (4, 5), RGC loss and visual field defects may also occur in normal-tension glaucoma, a complex optic neuropathy with vascular, mechanical, and genetic factors contributing to disease development (6).

Optic nerve head excavation can occur in both glaucomatous and congenital, non-glaucomatous conditions. Several congenital optic nerve anomalies, including morning glory disc anomaly (MGDA) (7, 8), optic nerve coloboma (9), and peripapillary staphyloma (10), are characterized by abnormal excavation of the optic disc and may be associated with visual impairment (11). However, these conditions exhibit distinct morphological features that allow their clinical differentiation (11).

Proper optic nerve development depends on precise regulation of neuronal polarity, axon formation, and cytoskeletal dynamics. Dihydropyrimidinase-like 2 (*Dpysl2*) regulates neurite outgrowth, axonal development, and microtubule assembly during nervous system development (12–14). However, the contribution of DPYSL2 to optic nerve development and congenital optic nerve abnormalities remains unclear. In zebrafish, *Dpysl2* is expressed in RGCs, and its knockdown impairs retinal axon elongation, supporting its conserved function in nervous system development (15).

Multiple mouse models have been developed to mimic glaucoma-associated IOP elevation and RGC degeneration, including the DBA/2J and *Col4a1* mutant mouse models with ODC phenotype (16–19); however, there are no isolated mouse models of the optic nerve head excavation phenotype.

Here we identified a bilateral ODC-like phenotype in dCas9-SPH^ki/ki^ mice (20), representing an optic nerve pathophysiology that develops in the absence of IOP elevation. We further investigated whether these features are more consistent with a congenital optic nerve malformation or with a glaucoma-like phenotype independent of elevated IOP. In addition, we have shown the potential relevance of the *Dpysl2* locus to this phenotype. This model may provide a unique system for studying structural features of optic nerve head excavation that are largely absent in conventional mouse models.

## Materials and Methods

### Animals

All animal experiments were approved by the Acibadem Mehmet Ali Aydınlar University Animal Experiment Local Ethics Committee under ACU-HADYEK 2023/42. Animal experiments were conducted in accordance with the Association for Research in Vision and Ophthalmology’s statement on the use of animals in research. Mice were kept on a 12-hour light/dark cycle with ad libitum food and water. C57BL/6JRj control mice were obtained from Janvier Labs (Le Genest-Saint-Isle, France). dCas9-SPH transgenic animals were obtained from Jackson Laboratory (Strain #031645; Augusta, ME, USA) as heterozygotes (dCas9-SPH^ki/wt^) and bred with C57BL/6JRj mice in the F1 generation. F2 generation was intercrossed to generate dCas9-SPH^ki/ki^ mice.

### Fundus Fluorescence Imaging and Optical Coherence Tomography (OCT)

Tropicamide (0.5%) and phenylephrine hydrochloride (5%) eye drops were applied to dilate the pupils. Mice were anesthetized with 5% isoflurane (1 L/min) and placed on an animal stand, with a continuous 1.5% isoflurane (1 L/min) stream delivered via a facemask. 0.2% carbomer 980 topical gel (Viscotears, Bausch + Lomb, Kingston upon Thames, UK) was used to prevent eyes from drying (25). Fundus brightfield and fluorescence images were captured using the MicronIV microscope (Phoenix-Micron, Bend, OR, USA), and OCT was performed using the iVivo VET-OCT (OcuScience, Ann Arbor, MI, USA) according to the manufacturer’s instructions. OCT measurements were obtained at both peripheral and central retinal locations on the nasal and temporal sides of the retina, 711 μm and 948 μm from the optic nerve head, respectively.

### Flow Cytometry

Animals were euthanized using CO inhalation, and retinas were immediately isolated by holding the eyecup with curved forceps and cutting the cornea open with a scalpel. The eyecup was gently squeezed with curved forceps to remove the lens and vitreous, and the retina was isolated. The dissociation protocol from Siegert et al. (21) was used, and dissociated cells were analyzed using an LSRFortessa Cell Analyzer (BD Biosciences, San Jose, CA, USA). Flow cytometry data were analyzed using FlowJo software (version 10.10; BD Biosciences). Cell viability was assessed using DRAQ7 (BioLegend, San Diego, CA, USA; cat. no. 424001), according to the manufacturer’s instructions.

### Histology

Eyes were enucleated and fixed in Davidson’s fixative (GBL, Istanbul, Turkey; Cat. No. 2107) for 1 hour, briefly rinsed with PBS, punctured through the cornea, and fixed overnight at 4°C. Tissues were subsequently embedded in paraffin and sectioned at 10 μm thickness. Sections were stained with hematoxylin and eosin (H&E) using a standard protocol.

### PCR Genotyping

Genotyping primers (Table S1) and PCR protocols (#33223, #42384) were provided by The Jackson Laboratory (Bar Harbor, ME, USA). Common Forward and Wt Reverse primers were used for wild-type allele, while Common Forward and Mutant Reverse primers were used for mutant allele amplification. Both of the primer sets were targeting the dCas9-SPH insertion only in the *Dpysl2* gene. SPH forward and reverse primers were additionally used for detecting the dCas9-SPH cassette independent of the genomic insertion site. The expected PCR product sizes were 264 bp for the transgene using protocol #33223, and 510 bp for the mutant allele and 349 bp for the wild-type allele using protocol #42384 (The Jackson Laboratory) (Fig. S1). A 100 bp DNA ladder (GeneALL, Seoul, South Korea) was used as a size marker. PCR amplicons were analyzed by Agilent 2100 Bioanalyzer with the Agilent High Sensitivity DNA assay (Agilent Technologies, Santa Clara, CA, USA; Cat. No. 5067-4626) to assess amplicon size and verify the expected fragment profiles. Analysis was performed according to the manufacturer’s instructions.

### IOP Measurement

IOP was measured using a rebound tonometer according to the manufacturer’s instructions (TonoLab, Icare, Vantaa, Finland). In short, mice were anesthetized with 5% isoflurane (1 L/min). The tonometer probe was positioned perpendicular to the center of the cornea at approximately 1-2 mm. Six consecutive measurements were obtained for each eye, with each measurement representing the mean of five individual measurements (22).

### Optomotor Response Test

Optomotor response (OMR) test was performed using the OptoDrum (Striatech, Tübingen, Germany) according to the manufacturer’s protocol (23). Briefly, mice were placed on a stage surrounded on all four sides with LCD monitors, with mirrors on the top and bottom. The monitors displayed moving black and white stripes to trigger the optokinetic reflex. Head movements of mice were automatically detected, recorded, and analyzed by the OptoDrum software.

### Digital Droplet PCR (ddPCR)

Retinas were isolated and snap-frozen in liquid nitrogen (24). RNA was isolated from tissues using the High Pure RNA Isolation Kit (Roche Diagnostics GmbH, Mannheim, Germany; Cat. No. 11828665001). cDNA from the isolate was prepared using the High-Capacity cDNA Reverse Transcription Kit (Applied Biosystems, Waltham, MA, USA; 4368814). Synthesized cDNA was diluted in RNase/DNase-free water before ddPCR analysis as follows: 0,25 ng for *Gapdh* and *Rho*, and 1 ng for *Nefl*, *Opn4*, and *Pou4f1* (Table S2). ddPCR reaction mixture and PCR protocol were described previously (24). Primer sequences are available as supplementary information (Table S2).

## Results

### Analysis of Retinal Integrity and GFP Leakage Across Genotypes

The characterization of the ocular phenotype associated with the dCas9-SPH knock-in allele (Fig. 1) was performed using fundus imaging and optical coherence tomography (OCT) in dCas9-SPH^wt/wt^, dCas9-SPH^ki/wt^, and dCas9-SPH^ki/ki^ mice. Expression of the dCas9-SPH-T2A-GFP polycistronic transcript required removal of the loxP-flanked STOP cassette through exogenous expression of Cre recombinase. However, fundus fluorescence imaging unexpectedly showed GFP fluorescence in the dCas9-SPH animals in the absence of Cre recombinase, indicating leaky expression of the transgenic cassette. During subsequent breeding and routine retinal imaging, we observed that a subset developed a distinct dark circular region surrounding the optic nerve head in fundus images. Representative fundus images showed a normal optic nerve head morphology in dCas9-SPH^wt/wt^ mice (Fig. 1A). Similarly, dCas9-SPH^ki/wt^ mice exhibited an optic disc appearance comparable to dCas9-SPH^wt/wt^ animals, with no detectable structural abnormalities (Fig. 1B). In contrast, dCas9-SPH^ki/ki^ mice displayed a pronounced excavation of the optic nerve head, consistent with ODC (Fig. 1C). Fluorescence fundus imaging also confirmed genotype-dependent GFP expression. As expected, no GFP fluorescence was detected in dCas9-SPH^wt/wt^ animals. Both dCas9-SPH^ki/wt^ and dCas9-SPH^ki/ki^ mice exhibited retinal GFP expression. GFP fluorescence appeared more intense and widespread in dCas9-SPH^ki/ki^ animals compared with dCas9-SPH^ki/wt^ models, consistent with the presence of two copies of the knock-in allele (Fig. S2).

**Figure 1.**
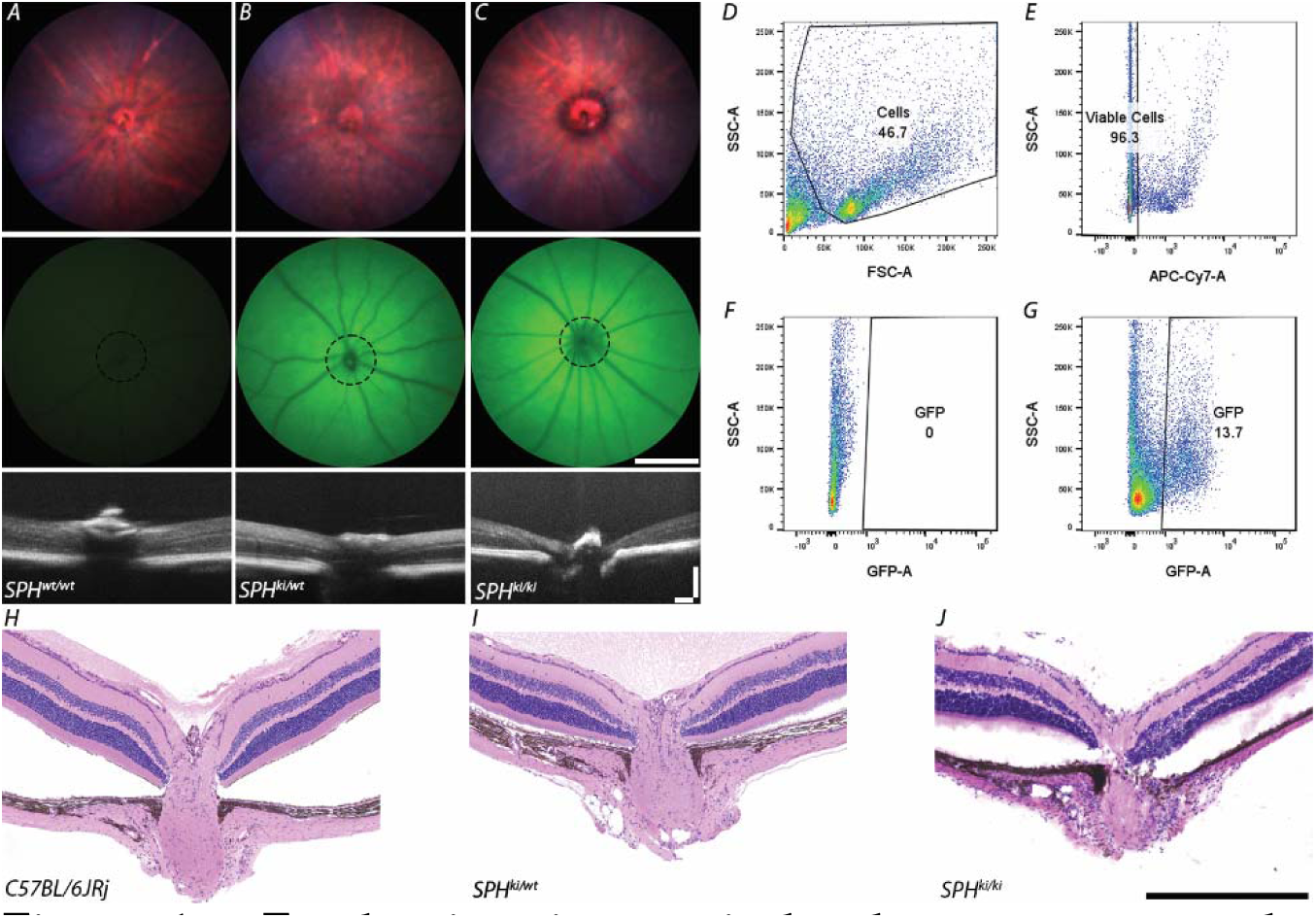
Fundus imaging, optical coherence tomography (OCT), flow cytometric assessment and H&E staining of dCas9-SPH mice. **Fundus and OCT imaging**: Fundus bright-field and fluorescence images of **(A)** dCas9-SPH^wt/wt^, **(B)** dCas9-SPH^ki/wt^, and **(C)** dCas9-SPH^ki/ki^ mice. Under high-exposure settings, leaky GFP fluorescence was observed in both dCas9-SPH^ki/wt^ and dCas9-SPH^ki/ki^ animals, whereas optic disc cupping (ODC) was observed exclusively in dCas9-SPH^ki/ki^ mice. OCT images further demonstrate the ODC phenotype in dCas9-SPH^ki/ki^ animals. Gating strategy: **(D)** Retinal cells were gated based on forward scatter area (FSC-A) and side scatter area (SSC-A) characteristics to exclude debris. **(E)** Viable cells were identified using DRAQ7 staining, detected in the APC-Cy7 channel. Transgene expression analysis: **(F)** Retinal cells from dCas9-SPH^wt/wt^ mice showed no detectable GFP expression. **(G)** 13.7% of retinal cells from both dCas9-SPH^ki/wt^ and dCas9-SPH^ki/ki^ mice were GFP-positive. **Histological analysis:** H&E-stained whole-eye sections from **(H)** C57BL/6JRj, **(I)** dCas9-SPH^ki/wt^, and **(J)** dCas9-SPH^ki/ki^ mice. Scale bars: 500 μm for fundus and H&E images; 200 μm for OCT images.

Then, OCT imaging demonstrated normal retinal architecture in both dCas9-SPH^wt/wt^ and dCas9-SPH^ki/wt^ mice. In contrast, OCT scans from dCas9-SPH^ki/ki^ mice revealed localized thinning and marked excavation of the retinal tissue around the optic nerve head corresponding to the cupping observed in fundus images. Despite the altered optic nerve morphology, the overall retinal lamination remained largely preserved with no obvious disruption of the retinal layers (Fig. 1).

Retinal cells were analyzed by flow cytometry (Fig.1 D) to evaluate the transgene expression at the cellular level. As expected, GFP-positive cells were not detected in dCas9-SPH^wt/wt^ retinal samples, whereas retinal cells isolated from dCas9-SPH knock-in mice contained a distinct GFP-positive population (13.7%), which confirms the leakage of the transgene without any Cre recombinase activity.

### PCR-Based Genotyping of dCas9-SPH Mice

The ODC-like structural abnormality suggests that this phenotype may be linked to the dCas9-SPH knock-in allele. However, dCas9-SPH animals were generated by piggyBac transposon system, and it was unclear whether the transgene had integrated at multiple genomic sites or only at the *Dpysl2* locus on chromosome 14 (20). Therefore, we designed primers specifically targeting the cassette insertion at the *Dpysl2* locus and the cassette itself.

To distinguish between homozygous knock-in (^ki/ki^), heterozygous (^ki/wt^), and wild-type (^wt/wt^) dCas9-SPH mice, three independent PCR reactions were performed for each animal (Fig. 2A and Fig. S1). The first reaction used the common forward primer (Common F), located in the *Dpysl2* genomic sequence, and the wild-type reverse primer (Wt R) to amplify the endogenous allele (Fig. 2B). The second reaction used the common forward primer (Common F) and the mutant reverse primer (Mutant R) to amplify the knock-in allele at the *Dpysl2* locus (Fig. 2C). A third PCR reaction using a separate primer pair targeting the dCas9-SPH cassette independently of its genomic insertion site was performed as well (Fig. S1). The wild-type PCR band was detected in dCas9-SPH^wt/wt^ and dCas9-SPH^ki/wt^ mice, as well as in the C57BL/6JRj control, but was absent in dCas9-SPH^ki/ki^ animals.

**Figure 2.**
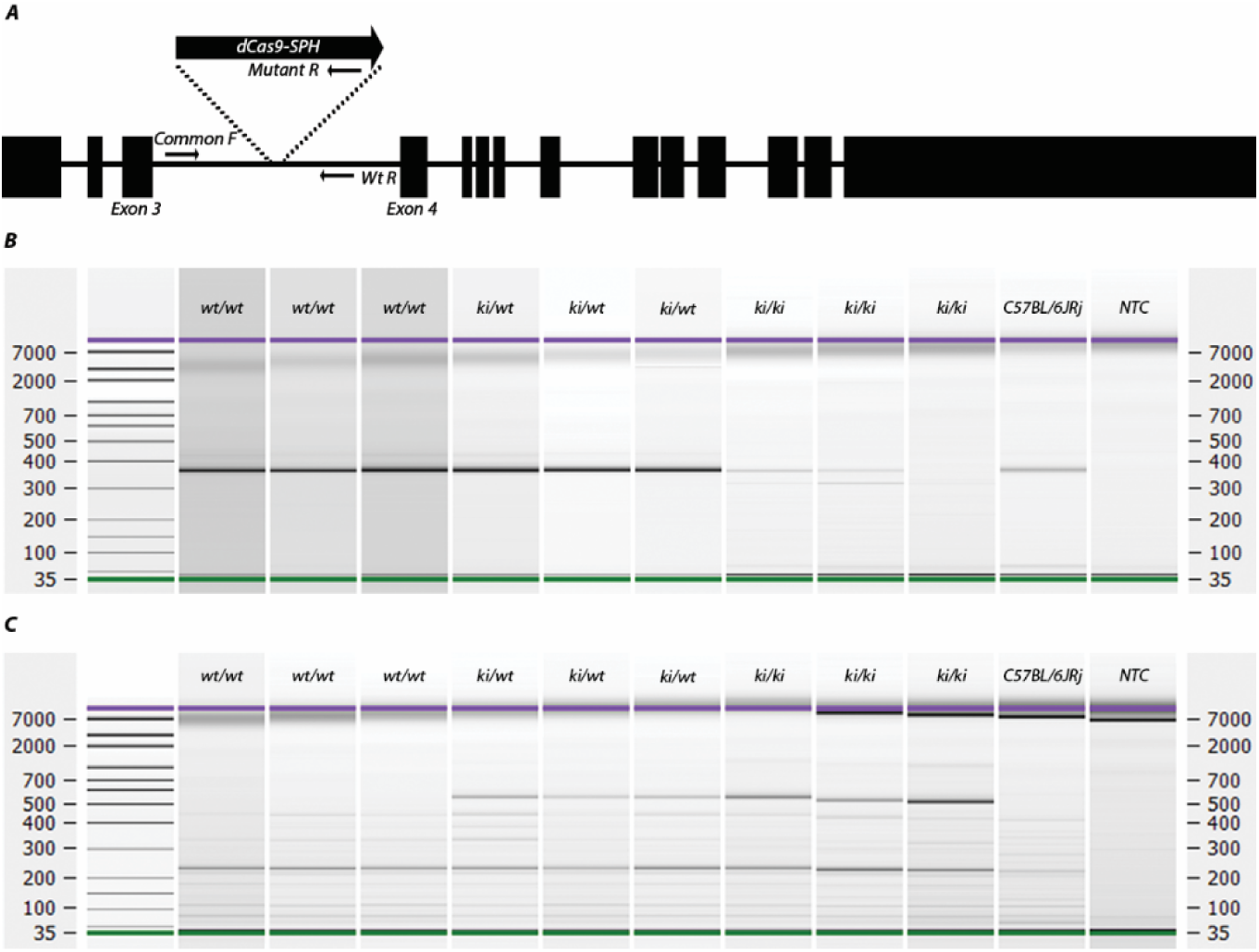
Bioanalyzer analysis of dCas9-SPH PCR products. **A)** Schematic showing genotyping primer locations on the *Dpysl2* gene. **B)** Wild-type and **C)** mutant primer sets targeting the dCas9-SPH insertion site, provided by The Jackson Laboratory, were used for PCR. PCR products were analyzed using a Bioanalyzer to assess fragment size and confirm the expected amplicon profiles.

In contrast, the knock-in-specific PCR band confirmed the presence of the dCas9-SPH insertion at the *Dpysl2* locus. dCas9-SPH^ki/ki^ mice exhibited only the knock-in-specific PCR band, while dCas9-SPH^ki/wt^ mice showed bands in both PCR reactions, consistent with the presence of one mutant and one wild-type allele. These results show that the PCR genotyping reliably distinguishes dCas9-SPH^ki/ki^, dCas9-SPH^ki/wt^, and dCas9-SPH^wt/wt^ mice based on the insertion at the *Dpysl2* locus and was subsequently used to confirm genotypes throughout the study.

Importantly, the designation of homozygous (ki/ki), heterozygous (ki/wt), or wild-type (wt/wt) refers specifically to the dCas9-SPH insertion at the *Dpysl2* locus on chromosome 14. To determine whether the dCas9-SPH cassette could also be detected independently of this insertion, we compared the results of the cassette-specific PCR with those of the *Dpysl2* insertion-specific PCR. Among the 36 animals examined, no animal was positive for the dCas9-SPH cassette without also being positive for the chromosome 14 insertion. Thus, in all animals analyzed, detection of the dCas9-SPH cassette was associated with its insertion at the *Dpysl2* locus.

A total of 36 mice were included in the phenotypic characterization of the dCas9-SPH mouse line to determine whether the ODC was associated with the dCas9-SPH knock-in genotype, and the fundus and OCT findings were compared with PCR genotyping results for each animal. Fundus imaging, OCT, and PCR genotyping were performed in 11 dCas9-SPH^wt/wt^, 15 dCas9-SPH^ki/wt^, and 10 dCas9-SPH^ki/ki^ animals (Table 1). PCR genotyping confirmed complete concordance between genotype and phenotype, with all animals displaying optic disc cupping identified as homozygous for the dCas9-SPH knock-in allele (Fig. S2). In addition to the ocular phenotype, dCas9-SPH^ki/ki^ mice exhibited systemic abnormalities, including impaired self-grooming, stereotypic circling behavior, and reduced survival, with many animals dying prematurely. In contrast, dCas9-SPH^ki/wt^ mice appeared phenotypically normal and did not exhibit these behavioral abnormalities or early lethality. Consistent with these observations, we detected ODC in dCas9-SPH^ki/ki^ mice but not in dCas9-SPH^ki/wt^ littermates, indicating that the phenotype is associated with homozygosity of the dCas9-SPH knock-in allele.

**Table 1.** Distribution of characterized animals across genotypes.

| *Genotype* | *Fundus Imaging* | *OCT* | *Genotyping* | *ODC by Fundus/OCT* | *Behavioral Phenotype* |
|---|---|---|---|---|---|
| *dCas9-SPH<sup>wt/wt</sup>* | *11* | *11* | *11* | *0/11* | *None* |
| *dCas9-SPH<sup>ki/wt</sup>* | *15* | *15* | *15* | *0/15* | *None* |
| *dCas9-SPH<sup>ki/ki</sup>* | *10* | *10* | *10* | *10/10* | *Present* |

### IOP Changes in dCas9-SPH^ki/ki^ Mice

Optic disc cupping in dCas9-SPH^ki/ki^ mice raised the possibility that the observed structural abnormality might be associated with glaucoma (25). Since elevated IOP is a major risk factor for glaucomatous optic neuropathy (4), we then tested whether the optic disc phenotype was accompanied by altered IOP. IOPs of dCas9-SPH mice were measured (Fig. 3A). No significant difference (p>0.05) was detected between the average IOPs of 6-8 weeks old age-matched dCas9-SPH^wt/wt^ (17,58 mmHg), dCas9-SPH^ki/wt^ (17,66 mmHg), and dCas9-SPH^ki/ki^ (18,06 mmHg) mice, which indicates that the dCas9-SPH knock-in allele does not affect baseline IOP under experimental conditions. This suggests that the optic disc cupping observed in dCas9-SPH^ki/ki^ mice is not associated with ocular hypertension.

**Figure 3.**
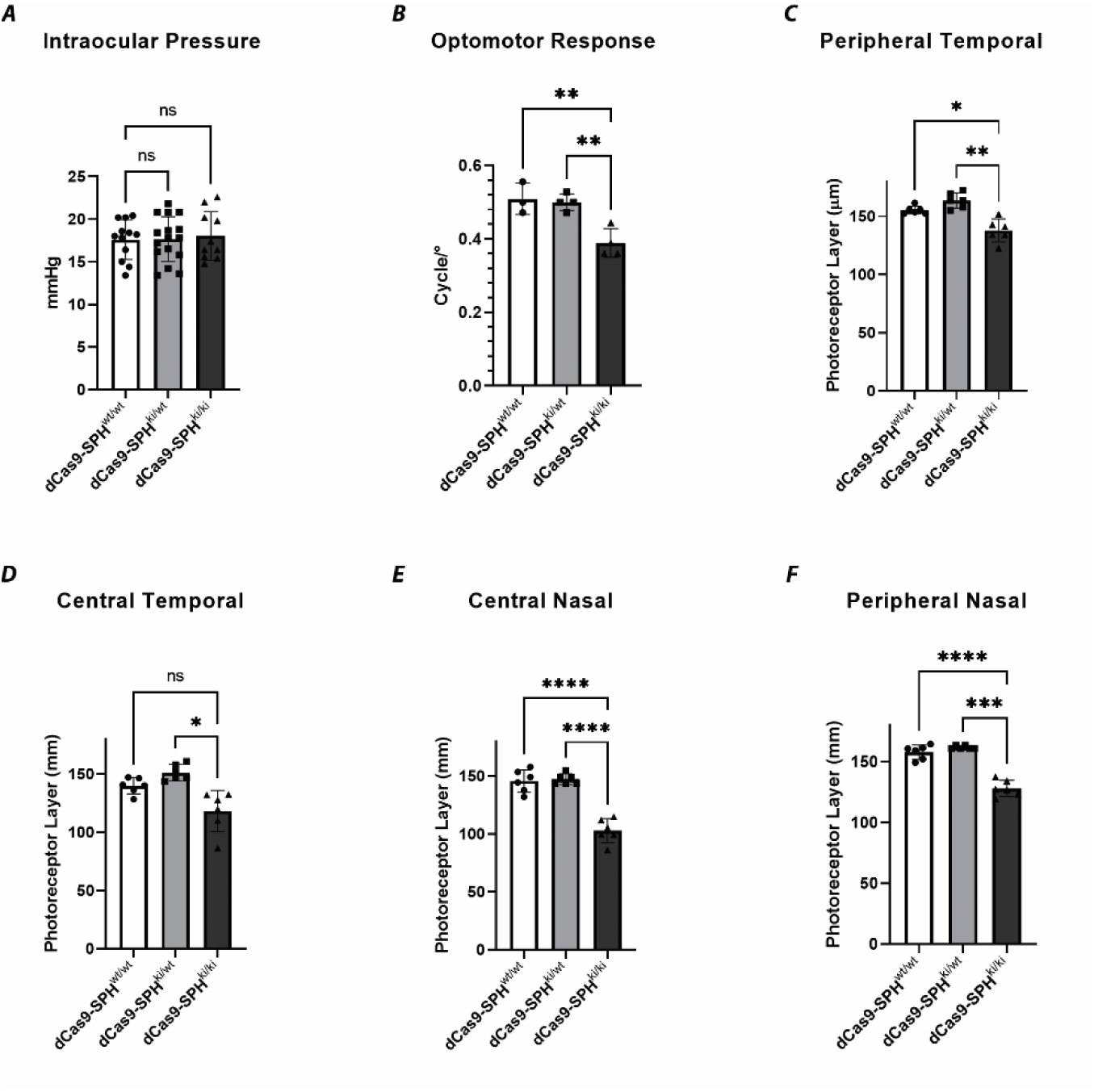
Structural and functional ocular assessments of dCas9-SPH mice. **A)** IOP of 6-8-week-old dCas9-SPH^wt/wt^ (n=12), dCas9-SPH^ki/wt^ (n=16), and dCas9-SPH^ki/ki^ (n=10) mice were measured. The collected data showed no significant difference between three genotypes. **B)** OMR test was performed on 4-8-week-old age-matched dCas9-SPH^wt/wt^ (n=3), dCas9-SPH^ki/wt^ (n=4), dCas9-SPH^ki/ki^ (n=4) mice. **C-F)** Photoreceptor layer thickness of 4-weeks old age-matched dCas9-SPH^wt/wt^ (n=6), dCas9-SPH^ki/wt^ (n=6), dCas9-SPH^ki/ki^ (n=6) mice were measured from OCT images. Measurements were obtained at central **(D, E)** and peripheral **(C, F)** retinal locations positioned 711µm and 948µm away from the optic nerve head on the nasal and temporal sides, respectively. Statistical analysis: IOP and OMR test data were analyzed using one-way ANOVA followed by Dunnett’s and Tukey’s multiple-comparisons tests, respectively. Photoreceptor layer thickness at each measurement location was analyzed using Welch’s one-way ANOVA followed by Dunnett’s T3 multiple-comparisons test. Means ± S.D. is shown. ns, not significant, *P<0.05; **P<0.01, ***P<0.001, ****P<0.0001.

### Visual Function in dCas9-SPH^ki/ki^ Mice

Since optic disc abnormalities can impair visual function independent of elevated IOP (25), we next assessed visual acuity with the OMR test. Visual acuity of dCas9-SPH^ki/ki^ mice was reduced by 23.67% (p=0.005) and 22.25% (p=0.0051) compared to dCas9-SPH^wt/wt^ and dCas9-SPH^ki/wt^ mice, respectively. No significant difference (p>0.05) in visual acuity was found between dCas9-SPH^ki/wt^ and dCas9-SPH^wt/wt^ mice (Fig. 3B). These findings indicate that the ODC phenotype in dCas9-SPH^ki/ki^ mice is accompanied by partially impaired visual function, whereas dCas9-SPH^ki/wt^ mice maintain normal visual acuity in the absence of apparent optic nerve head abnormalities.

### Retinal Layer Thickness in dCas9-SPH^ki/ki^ Mice

Consistent with the structural abnormalities identified by OCT and fundus imaging, H&E-stained retinal sections revealed a distinct ODC phenotype in dCas9-SPH^ki/ki^ mice. While retinal sections from C57BL/6JRj and dCas9-SPH^ki/wt^ mice showed no apparent abnormalities in the optic disc region, sections from dCas9-SPH^ki/ki^ mice exhibited a pronounced depression or excavation in the region where the optic nerve exits the eye. This morphological alteration was not observed in dCas9-SPH^wt/wt^ or dCas9-SPH^ki/wt^ mice, while the overall retinal layer organization remained largely preserved.

Retinal layer thickness of dCas9-SPH mice was measured to determine whether structural alterations to the retina extended beyond the optic disc or were accompanied by retinal degeneration. Photoreceptor layer thickness was quantified in dCas9-SPH^wt/wt^, dCas9-SPH^ki/wt^, and dCas9-SPH^ki/ki^ mice. dCas9-SPH^ki/ki^ mice exhibited a significant reduction in the combined photoreceptor layer, including the inner nuclear layer, outer plexiform layer, outer nuclear layer, external limiting membrane, inner segments, and outer segments, compared with dCas9-SPH^wt/wt^ mice, except the central temporal region (Fig. 3C-F). Similar reductions were also observed between dCas9-SPH^ki/ki^ and dCas9-SPH^ki/wt^ mice at all retinal locations (Fig. 3D). However, despite these differences, the overall retinal lamination remained preserved, and the changes were more prominent in the central regions closer to the optic nerve head excavation, suggesting morphological alterations rather than widespread retinal degeneration.

### ddPCR-Based Analysis of Retinal Gene Expression

The decrease in visual acuity in dCas9-SPH^ki/ki^ animals, along with thinning of the outer retinal layers, prompted investigation of whether RGC and photoreceptor marker expression reflected these structural changes. Thus, we analyzed the expression levels of four retinal genes, *Pou4f1*, *Opn4*, *Nefl*, and *Rho*, relative to the housekeeping gene *Gapdh* using ddPCR in dCas9-SPH^wt/wt^, dCas9-SPH^ki/wt^, and dCas9-SPH^ki/ki^ mice (Fig. 4). *Pou4f1*, a marker of RGCs (26), showed no significant difference in expression between dCas9-SPH^wt/wt^, dCas9-SPH^ki/wt^, and dCas9-SPH^ki/ki^ mice, indicating that *Pou4f1* expression is preserved across genotypes (Fig. 4A). Likewise, *Opn4*, the photopigment expressed in intrinsically photosensitive RGCs projecting to the suprachiasmatic nucleus, showed no significant difference in transcription levels in dCas9-SPH^ki/ki^ mice (Fig. 4B). Similarly, *Nefl* expression, a marker of neuronal integrity (27), was unchanged among the three dCas9-SPH genotypes (Fig. 4C). Lastly, rod photoreceptor visual pigment *Rho* expression was checked (28), and no significant difference in expression was found between dCas9-SPH^wt/wt^, dCas9-SPH^ki/wt^, and dCas9-SPH^ki/ki^ (Fig. 4D). Together, these findings indicate that the reduced visual acuity in dCas9-SPH^ki/ki^ mice occurs despite preserved RGC and photoreceptor marker expression, suggesting that the visual impairment may be associated with altered optic nerve head morphology and potentially disrupted neuronal connectivity.

**Figure 4.**
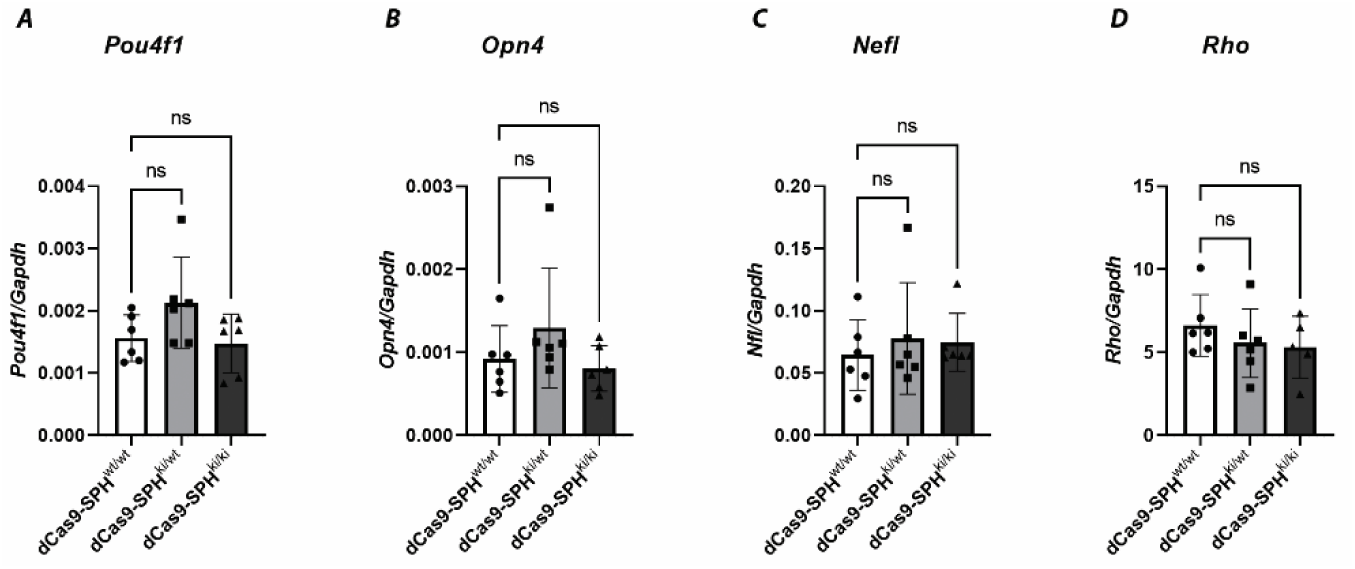
Expression analysis of RGC and photoreceptor markers in dCas9-SPH mice. Expression levels of **A)** *Pou4f1*, **B)** *Opn4*, **C)** *Nefl* and **D)** *Rho* genes were analyzed for dCas9-SPH^wt/wt^, dCas9-SPH^ki/wt^, and dCas9-SPH^ki/ki^ mice by ddPCR. The sample size was n=6 for all groups and genes, except for *Rho* expression in dCas9-SPH^ki/ki^ mice (n=5). Gene expression levels were normalized to the housekeeping gene *Gapdh*. Means ± S.D. is shown. One-way ANOVA with Dunnett’s post-tests was used to compare mean expression levels of dCas9-SPH^wt/wt^ to each genotype. ns, not significant

### *Dpysl2* transcript expression downstream of the insertion site in dCas9-SPH mice

Since the insertion of the dCas9-SPH cassette within intron 3 of the endogenous *Dpysl2* locus on chromosome 14, as reported by The Jackson Laboratory and confirmed by our results (Fig. 5A), we next examined whether this insertion altered *Dpysl2* transcript abundance.

**Figure 5.**
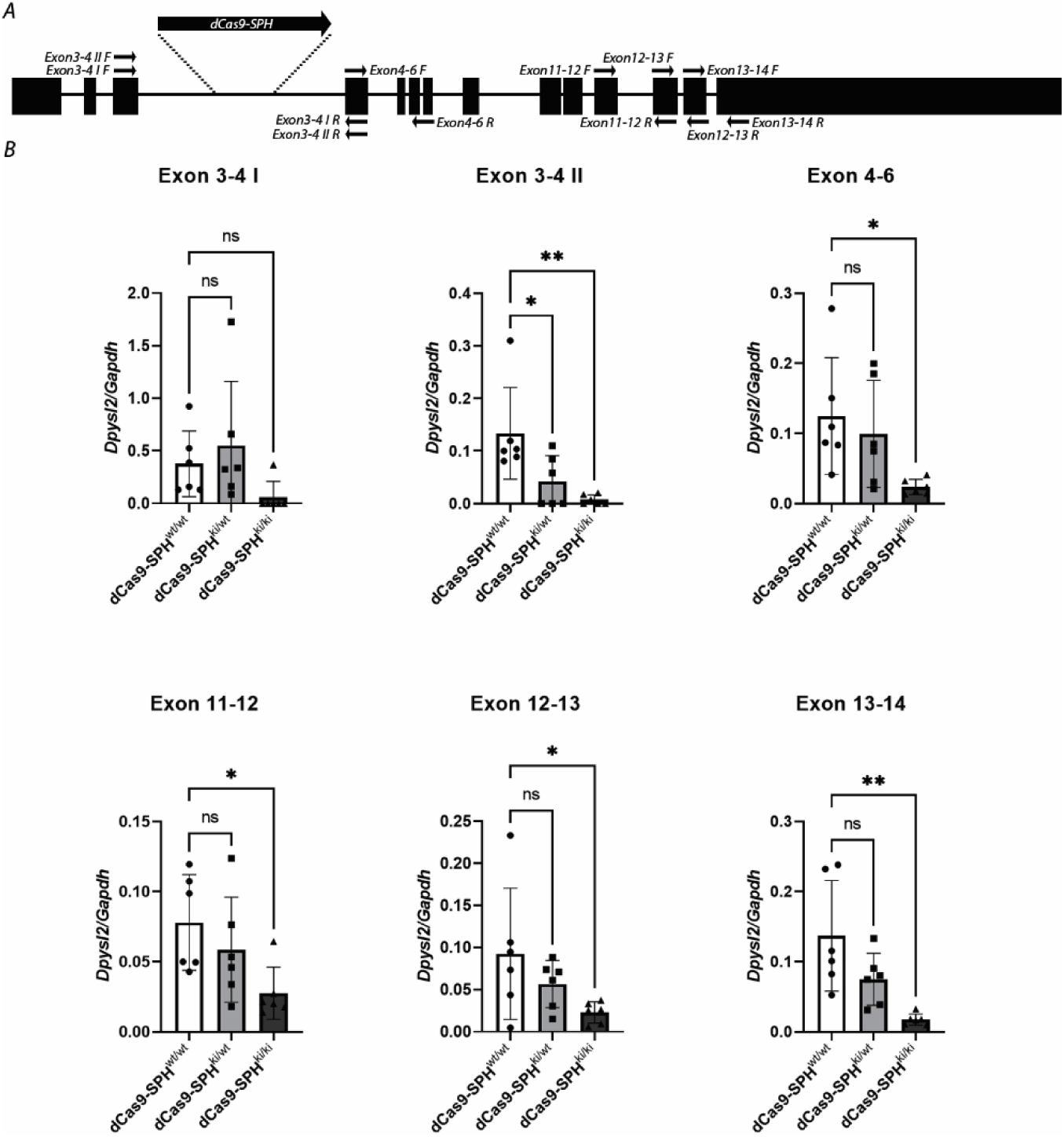
*Dpysl2* knockout in dCas9-SPH mice. **A)** Schematic showing dCas9-SPH insertion into intron 3 of *Dpysl2*. ddPCR primers targeting exons 3, 4, 5, 6, 11, 12, 13 and 14. **B)** ddPCR results showing *Dpysl2* knockout due to dCas9-SPH insertion. One-way ANOVA with Dunnett’s post-tests was used to compare mean *Dpysl2* expression levels of dCas9-SPH^wt/wt^ mice (n=6) with dCas9-SPH^ki/wt^ (n=6) and dCas9-SPH^ki/ki^ (n=6). A test for linear trend across genotypes was also performed. Means ± S.D. is shown. ns, not significant, *P<0.05; **P<0.01.

To determine whether any effects were restricted to regions adjacent to the insertion site or extended throughout the transcript, ddPCR assays using multiple exon-spanning primer sets targeting exon junctions 3-4, 4-6, 11-12, 12-13, and 13-14 were performed.

Analysis of the exon 3-4 junction using two different primer sets (Exon 3-4 I and Exon 3-4 II, Fig. 5B) showed a consistent reduction in *Dpysl2* expression in dCas9-SPH^ki/ki^ mice compared with dCas9-SPH^wt/wt^ animals, with dCas9-SPH^ki/wt^ mice exhibiting intermediate expression levels. This reduction was statistically significant with Exon 3-4 II, while Exon 3-4 I showed a similar reduction that did not reach statistical significance (p>0.05).

Analysis of transcript regions located downstream of the insertion site demonstrated a more pronounced reduction in *Dpysl2* expression. Expression of the exon 4-6 junction was significantly decreased in dCas9-SPH^ki/ki^ mice relative to dCas9-SPH^wt/wt^ controls, while dCas9-SPH^ki/wt^ mice showed a moderate reduction (Fig. 5B). Similarly, transcript levels spanning exon junctions 11-12, 12-13, and 13-14 were significantly reduced in dCas9-SPH^ki/ki^ mice compared with dCas9-SPH^wt/wt^ animals, and dCas9-SPH^ki/wt^ mice generally exhibited moderate expression levels (Fig. 5B).

Together, these results demonstrated a consistent reduction in *Dpysl2* transcript expression across multiple exon junctions. This is consistent with an association between dCas9-SPH transgene insertion and decreased endogenous *Dpysl2* expression

## Discussion

In this study, we identified a bilateral ODC phenotype in dCas9-SPH^ki/ki^ mice, characterized by a dark circular region surrounding the optic nerve head on fundus imaging and localized retinal thinning around the optic nerve head detected by OCT. One key finding of this study was the complete concordance between genotype and phenotype. PCR-based genotyping confirmed that ODC was observed exclusively in dCas9-SPH^ki/ki^ mice, whereas all dCas9-SPH^wt/wt^ and dCas9-SPH^ki/wt^ littermates exhibited normal optic nerve morphology. Although ODC is commonly associated with glaucomatous neurodegeneration, it can also occur in congenital optic nerve abnormalities and non-glaucomatous optic neuropathies (25). Several findings in our model argue against classical glaucoma and instead support a congenital structural abnormality of the optic nerve head. The histological findings provide support for this interpretation. In particular, the pronounced excavation of the optic cup may indicate abnormal formation or organization of the tissues surrounding the optic nerve head, rather than a change restricted to retinal thickness. The absence of elevated IOP in dCas9-SPH^ki/ki^ mice also supports this interpretation, since elevated IOP is a major modifiable risk factor for glaucoma (Fig. 3A) (4). Moreover, the expression of RGC-associated markers, such as *Pou4f1* and *Nefl,* was preserved between genotypes. Since RGC loss is a defining pathological feature of glaucoma (4), the preserved expression of these markers and the histology findings suggest that the ODC observed in dCas9-SPH^ki/ki^ mice is not accompanied by a detectable reduction in the RGC-associated transcripts. Together, these findings indicate that the observed ODC morphology is unlikely to result from glaucomatous neurodegeneration associated with elevated IOP.

Functional assessment using the OMR test showed a reduction in visual acuity in dCas9-SPH^ki/ki^ mice compared to dCas9-SPH^wt/wt^ and dCas9-SPH^ki/wt^ animals (Fig. 3B). This reduction was accompanied by thinning of the photoreceptor layer detected by OCT (Fig. 3). This indicates that visual impairment is associated with retinal structural abnormalities in addition to changes at the optic nerve head. Interestingly, expressions of the photoreceptor marker *Rho* also remained unchanged despite these structural alterations (Fig. 4). Congenital optic nerve anomalies often present with reduced visual function despite preserved retinal architecture, indicating that the disruption of optic nerve development alone can impair visual signaling (29). Visual impairment in these conditions is thought to arise from abnormal optic nerve head development, disorganized RGC axons, and defective transmission of visual information to central visual pathways (29). These findings suggest that reduced visual acuity is more likely related to morphological abnormalities of the retina and optic nerve head than to widespread RGC or photoreceptor degeneration.

Another notable observation was the presence of GFP fluorescence in retinal cells of both dCas9-SPH^ki/wt^ and dCas9-SPH^ki/ki^ animals, indicating leaky SPH cassette expression. The SPH system was designed as a Cre-inducible transcriptional activation platform; however, Cre-inducible systems have been reported to have unintended basal expression (30). One possible explanation is that P2A and T2A self-cleaving peptides may allow low-level translation of downstream elements even when upstream regulatory elements are not fully active (30). ODC being restricted to dCas9-SPH^ki/ki^ animals indicates that leaky expression alone is unlikely to account for the ODC phenotype.

A major finding of this study is the marked reduction in *Dpysl2* transcript expression observed in dCas9-SPH^ki/ki^ mice. Since the dCas9-SPH transgene is inserted within intron 3 of the endogenous *Dpysl2* locus, reduced gene expression is consistent with disruption caused by transgene insertion. Interestingly, although dCas9-SPH^ki/wt^ mice carry the dCas9-SPH insertion in one allele of the *Dpysl2* locus and exhibit a trend toward reduced *Dpysl2* transcript expression, they do not display the ODC phenotype observed in dCas9-SPH^ki/ki^ animals. This suggests that the remaining wild-type allele may provide sufficient *Dpysl2* expression to support normal optic nerve head morphology. Thus, structural abnormalities emerge only when both alleles are affected. One possible explanation is that transgene insertion may disrupt intronic regions and alter transcriptional efficiency, mRNA processing, and splicing, resulting in reduced gene expression (31, 32). DPYSL2 plays an essential role in axon elongation, axon guidance, and microtubule organization, all of which are required for normal neuronal connectivity (33, 34). In addition, DPYSL2 regulates retinal axon development, and its knockdown in zebrafish results in truncated retinal axons and premature termination of axonal growth (15). Consistent with these observations, *Dpysl2* deficiency has been associated with impaired axonal growth, abnormal neuronal development, and behavioral abnormalities, highlighting its importance during nervous system development (34). Although *Dpysl2*-deficient mouse models have been extensively used to investigate its role in neuronal development and behavior, the effects of *Dpysl2* deficiency on ocular development and optic nerve morphology have not been comprehensively characterized (15, 34). Given the established role of DPYSL2 in regulating cytoskeletal dynamics and axonal organization (13, 35), reduced *Dpysl2* expression could impair the coordinated growth and arrangement of RGC axons during development. Such developmental defects may alter optic nerve head architecture without necessarily causing the RGC degeneration that characterizes glaucomatous optic neuropathy. Preserved RGC marker expression supports this interpretation despite the pronounced optic disc phenotype. Future studies using independent *Dpysl2* loss-of-function models or rescue approaches will be important to determine whether reduced DPYSL2 activity is sufficient to recapitulate the optic nerve abnormalities observed in the present study.

The optic nerve’s structural appearance in dCas9-SPH^ki/ki^ animals shares similarities to congenital optic nerve dysplasias. MGDA is one such congenital condition characterized by a funnel-shaped optic disc and abnormal vascular patterning (7). MGDA is classically considered a predominantly unilateral congenital optic nerve malformation; however, bilateral cases have been reported, particularly in association with broader craniofacial, midline, or central nervous system developmental abnormalities (36). Consistent with this observation, the ODC phenotype in the present dCas9-SPH model was uniformly bilateral and occurred in conjunction with neurological and behavioral abnormalities. The behavioral abnormalities observed in dCas9-SPH^ki/ki^ animals suggest the involvement of broader neurological dysfunction. Circling behavior, impaired grooming, and developmental delay are frequently associated with nervous system abnormalities, especially those affecting axonal connectivity and neuronal circuit formation (37). Previous studies of *Dpysl2* knockout mouse models have reported similar behavioral phenotypes, including altered movement and neurodevelopmental deficits (34). This pattern suggests that the ocular phenotype may reflect a generalized neurodevelopmental defect rather than an isolated optic nerve anomaly. Importantly, unlike the clinical heterogeneity and often sporadic occurrence of human MGDA, our model’s phenotype is associated with a defined genomic insertion at the *Dpysl2* locus and reduced *Dpysl2* expression. Although this model does not fully recapitulate the clinical spectrum of human MGDA, it may provide a valuable system for investigating DPYSL2-dependent mechanisms of optic nerve formation and congenital optic nerve dysgenesis.

## Acknowledgements

Animal husbandry, *in vivo* ocular phenotyping, and functional evaluations were facilitated by the Acibadem University Animal Facility. Histopathology and tissue analyses were performed in collaboration with the Virscio Pathology and Tissue Pharmacodynamics Laboratory.

## Author Contributions

HYA, GG, and MA contributed to the preparation of the manuscript. HYA, MA, GG, and ICTO performed the experiments. YT and GK contributed to the experimental work. RB performed the histological analyses, with contributions from MH. AM performed cell sorting. SO contributed to the animal experiments. HYA and GG prepared the figures. RB, ML, AN, MH, YT, and GK provided scientific input and contributed to the interpretation of the results. MT and CA conceived and designed the study, supervised the research, and provided critical revisions to the manuscript. All authors reviewed and approved the final manuscript.

## Data Availability Statement

The data generated for this study are available from the corresponding author upon request.

