## Supplementary Information for "Disruption of *Dpysl2* Causes Bilateral Optic Disc Cupping in Mice"

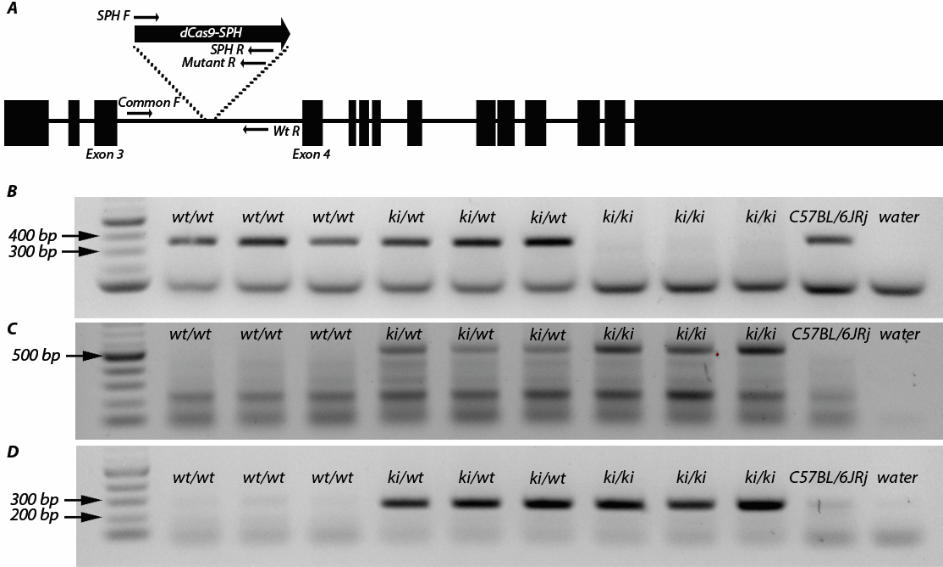

**Supplementary Figure 1. Representative Gel Image of dCas9-SPH PCR.** **A)** Schematic showing genotyping primer locations on the Dpysl2 gene. **B)** Wild-type (349 bp) and **C)** mutant (510 bp) primer sets targeting the dCas9-SPH insertion site, and **D)** mutant (264 bp) primer set targeting the SPH cassette were provided by The Jackson Laboratory.

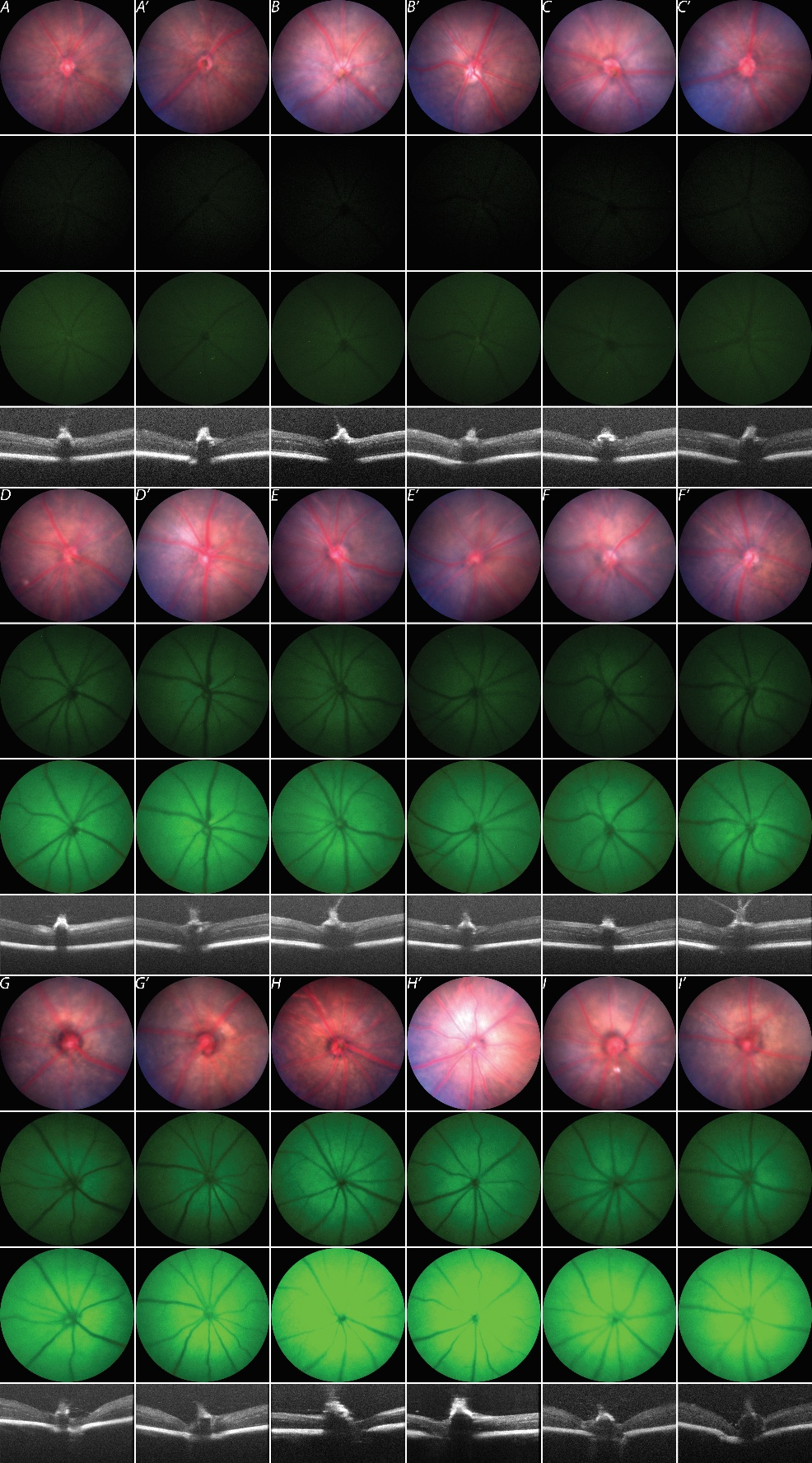

**Supplementary Figure 2. Representative Bilateral Fundus Brightfield, Fluorescence and OCT Images of dCas9-SPH mice.** Representative fundus bright-field, fundus fluorescence, and optical coherence tomography (OCT) images of both eyes from dCas9-SPH^wt/wt^, dCas9-SPH^ki/wt^, and dCas9-SPH^ki/ki^ mice. **A-C′** show dCas9-SPH^wt/wt^ mice, **D–F′** show dCas9-SPH^ki/wt^ mice, and **G–I′** show dCas9-SPH^ki/ki^ mice. For each animal, the left eye is indicated by the unprimed letter and the corresponding right eye by the primed letter. The top row shows fundus bright-field images, followed by GFP fluorescence images acquired at a gain setting of 18 with frame rates of 4 and 2, respectively. The bottom row shows corresponding OCT images. Bilateral optic nerve head excavation is evident in dCas9-SPH^ki/ki^ mice.

**Supplementary Table 1. PCR primer sets used for genotyping.**

| *Name* | *Jackson Number* | *Primer Sequence (5'-3')* |
| --- | --- | --- |
| *Common Forward* | *#59050* | *AGACAGGGGACTGGACAGAA* |
| *Wt Reverse* | *#59052* | *GCTCCGACATTGTGCAGATA* |
| *Mutant Reverse* | *#10507* | *TTATGTAACGCGGAACTCCA* |
| *SPH Forward* | *#40967* | *CACCATCTCCCTGCTGACA* |
| *SPH Reverse* | *#15020* | *CTGAACTTGTGGCCGTTTAC* |

**Supplementary Table 2. ddPCR primer sets used for gene expression analysis.**

| *Gene* | *Forward Sequence (5'-3')* | *Reverse Sequence (5'-3')* |
| --- | --- | --- |
| *Gapdh* | *CAGCAATGCATCCTGCACC* | *TGGACTGTGGTCATGAGCCC* |
| *Rho* | *CTTCACCTGGATCATGGCGTT* | *TCGTTGTTGACCTCAGGCTT* |
| *Nefl* | *CAAGGACGAGGTGTCGGAAA* | *TGATTGTGTCCTGCATGGCG* |
| *Opn4* | *CCAGCTTCACAACCAGTCCT* | *CAGCCTGATGTGCAGATGTC* |
| *Pou4f1* | *CCTCGTCTGAGAAGATCGCC* | *CGGTTCTCCAAAGGAGGGAG* |
| *Dpysl2 exon3-4 I* | *TGACCAGGGAATGACATCCG* | *ATGTCCACGTGCAGCGAATA* |
| *Dpysl2 exon3-4 II* | *CGGAGGGATTGACGTGCATA* | *CCACTGATCAAAGGCAGCCA* |
| *Dpysl2 exon4-6* | *CGGGGTAAACTCCTTCCTCG* | *GACTTGAGCTATGGCACCGA* |
| *Dpysl2 exon11-12* | *CCAAGACACACAACAGTGCTC* | *AGCCTGCTCCTTGCTTTGAT* |
| *Dpysl2 exon12-13* | *ACGGCACACTTCATGTCACT* | *CGTCACAGACACCTCGCATA* |
| *Dpysl2 exon13-14* | *CAGCTAAGACATCCCCTGCC* | *TCGTCAATCTGAGCACCAGAC* |
